# A complete near-perfect diploid pig genome illuminates the function and evolution of previously inaccessible regions

**DOI:** 10.64898/2026.12.26.776853

**Authors:** Meng Zhou, Zhongzi Wu, Zhou Zhang, Yizhong Huang, Mingpeng Zhang, Huipeng Du, Jiaqi Chen, Huanfa Gong, Xiaoyun Chen, Jianchao Hu, Yani Huang, Shiyuan Xiong, Chenjin Ling, Shulin Tang, Jiajia Zhu, Yang Zhang, Xiaodong Wei, Hong Wei, Yanhui Wu, Xinrong Zhang, Na Li, Weiwei Zhou, Chenliang Lai, Tianxiong Yao, Yingchun Sun, Zuoquan Chen, Dong Chen, Xinkai Tong, Jianzhen Huang, Weiwei Liu, Tao Jiang, Zhiyan Zhang, Huashui Ai, Lusheng Huang

**Affiliations:** National Key Laboratory for Swine Genetic Improvement and Germplasm Innovation, Ministry of Science and Technology of China; Jiangxi Agricultural University; Nanchang, 330045, China

## Abstract

We provide Sscrofa_Du2.0, the first complete near-perfect diploid genome assembly of a non-primate mammal, generated from a naturally heterozygous male pig with a high quality value of 100 at k-mer 31. We discovered a 50-bp tandem repeats (TR50) as the natural barcodes within the highly complex rDNA regions, enabling the first complete reconstruction of all rDNA arrays using our novel toolkit HiCorr. Comparison studies across families within the Suina suborder revealed ∼13.3 million years of TR50 conservation in the suid family and rDNA clustering by chromosomal locus in *Sus* but by species outside *Sus*. To elevate the Sscrofa_Du’s application value, we performed epigenomic profiling over 150 tissues, revealing regulatory potential in 16.05% of newly resolved regions, which harbored thousands of expression-associated variants. Genome-wide association analyses of as many as 300 complex traits in 2,197 pigs identified 28 previously undetected loci, from which a novel gene *ADAM6-2* was disclosed as a potential causative gene for sperm motility, a highly heritable male fertility trait but missed genetic loci in all previous GWASs. Evolutionary characterization of *ADAM6-2* across Suina suborder suggested its birth specifically happened to the Sumatran wild boar lineage about 0.96 million years ago, which may associated with the global radiation of *Sus scrofa* species. This origination was accompanied by the amplification of neighboring immunoglobulin heavy-chain variable (*IGHV*) gene segments within a recombination suppression region.

## INTRODUCTION

As complete telomere-to-telomere (T2T) mammalian genome assemblies become available, the challenge is shifting from closing sequence gaps to accurately reconstructing both parental haplotypes, particularly in highly repetitive regions.^1–4^ The rhesus macaque (*Macaca mulatta*) reference T2T-MMU8v2.0 achieved an estimated k-mer-based consensus quality value (QV) of 100 using a nearly homozygous cell line.^5^ However, the authors highlighted two key challenges: achieving near-perfect accuracy in a fully diploid genome and resolving long arrays of nearly identical ribosomal DNA (rDNA) repeats, which were still represented by consensus sequences in their assembly. Both challenges were also illustrated by the diploid human HG002 assembly, which reached a QV of 76.2, with all nine remaining gaps confined to rDNA arrays.^4^ In naturally heterozygous diploid genomes, sequence differences among reads may arise from sequencing bias, allelic variation, or divergence among closely related paralogs. These challenges become particularly acute in repetitive regions, where subtle sequence differences are often essential for distinguishing individual copies and reconstructing their organization.^6–8^ Achieving a QV of 100 at k-mer 31 while preserving haplotype- and copy-specific variation and resolving complex repeat arrays therefore remains an unachieved major challenge in diploid genome assembly.

Limited resolution of highly repetitive regions constrains studies of both repeat evolution and the genetic basis of complex traits. Ribosomal RNA genes, for example, occur in large tandem arrays whose constituent units maintain a high degree of sequence similarity through concerted evolution.^9,10^ In species with multiple rDNA loci, however, the extent to which sequence homogenization occurs within and between chromosomal loci remains difficult to establish because individual repeat units are rarely resolved in their native genomic context.^1,4^ Similarly, segmental duplications provide abundant substrates for gene duplication and functional diversification,^2,11,12^ yet their high sequence identity complicates variant detection and the identification of genetic associations with complex traits.^13–15^ The domestic pig (*Sus scrofa*), with 45S rDNA arrays on two chromosome pairs^16^ and extensive phenotypic and genomic resources,^17^ provides an opportunity to investigate both questions. Despite recent advances in pig T2T assemblies,^18–20^ the organization of individual rDNA units and the genetic dissection within highly duplicated regions remain poorly characterized.

Here, we present Sscrofa_Du2.0, a complete near-perfect diploid genome assembly of the pig (*Sus scrofa*), which improved upon our previous released, Sscrofa_Du1.0 (QV68.6, accession number JBSYGN000000000), achieved an estimated QV of 100 at k-mer 31 and a Genome Continuity Inspector (GCI) score of 100. To our knowledge, this represents the first diploid, haplotype-phased mammal genome outside primates to reach QV 100 and the first in mammals in which all rDNA arrays have been reconstructed from sequencing reads rather than the consensus sequence filling. We discovered that 45S rDNA units harbor 50-bp tandem repeats (TR50) with copy number variation’s CV up to 76.2%, enabling its use as natural barcodes for the rDNA units distinguishment. We then successfully reconstructed all four 45S rDNA arrays with our newly developed toolkit HiCorr for paralog-aware sequence correction, genome polishing, and rDNA array assembly. Comparative investigations across families within Suina suborder uncovered that rDNA homogenization occurs predominantly within chromosomal loci. Improved genome annotation enabled finer characterization of gene family expansions, functional divergence, and cell type–specific expression. Epigenomic profiles were examined across up to 150 tissues. Further systematic investigation of the newly assembled 291 Mb sequence variations on as many as 300 detailedly phenotyped complex traits were performed using our specifically experimental designed F6 mosaic population and large cohorts of commercial purebred boars, through which a novel gene, *ADAM6-2*, was uncovered as the potential causative gene for sperm motility, a highly heritable male fertility trait but missed genetic loci in all previous GWAS studies. This novel *Sus scrofa*–specific gene arose through co-duplication with an adjacent *IGHV* segment, suggesting a supergene-like architecture. Together, this work provides insights and a toolkit for complete near-perfect diploid genome assembly and illuminates the evolutionary and functional significance of previously inaccessible genomic regions.

## RESULTS

### A complete near-perfect diploid pig genome

Using a mother-son duo design, we assembled the diploid genome of a purebred Duroc boar by integrating 55× PacBio HiFi, 47× ultra-long ONT, 108× Hi-C, 141× Illumina, and 607× Bionano data (Figure S1; Table S1). Our duo phasing workflow has overcome the lack of paternal data to achieve a switch error rate of <0.24%, comparable to trio-based methods (e.g., 0.02-0.67% for the HG002 diploid genome; Figure S2; Table S2).^21^ We closed the initial 158 gaps through HiFi read extension or manual graph resolution and subsequently polished the assembly, following the CHM13 workflow^6^ (Figure S3). These efforts yielded the gapless diploid assembly Sscrofa_Du1.0 (released in 2025), with an estimated k-mer-based QV of 68.6 (k = 31).

We identified 22,400 error k-mers clustered in 1,242 regions of the Sscrofa_Du1.0 assembly. Of these regions, 81.2% overlapped homopolymers (HPs) or tandem repeats (TRs), predominantly those with repeat units of 1-6 bp (Figure 1A). These specific repeats are susceptible to platform-specific sequencing biases, posing a major obstacle to achieving near-perfect genome assemblies.^4–6^ Of the 2,105 correction variants, 83.7% lacked concordant support across all three sequencing platforms (HiFi, ONT, and Illumina) (Figures 1B and S4A). Variant support varied with repeat type and length: Illumina support increased in longer HPs as HiFi and ONT support declined, whereas ONT retained strong support in extended TR arrays, particularly multi-kilobase hexanucleotide repeats (Figures S4B–S4E). These complementary patterns motivated the development of HiCorr, which integrates variant calls from all three platforms to prioritize haplotype-consistent sequence paths with no error k-mers and minimal sequence edits (Figure 1C). This strategy resolved 1,140 regions, while an integrated k-mer graph algorithm resolved an additional 63 regions lacking suitable variant calls.^5^ Overall, HiCorr increased consensus quality to a QV of 81.47 and resolved 96.9% of the error-associated regions, leaving 39 unresolved, including 29 associated with assembly breakpoints (Table S3).

**Figure 1.**
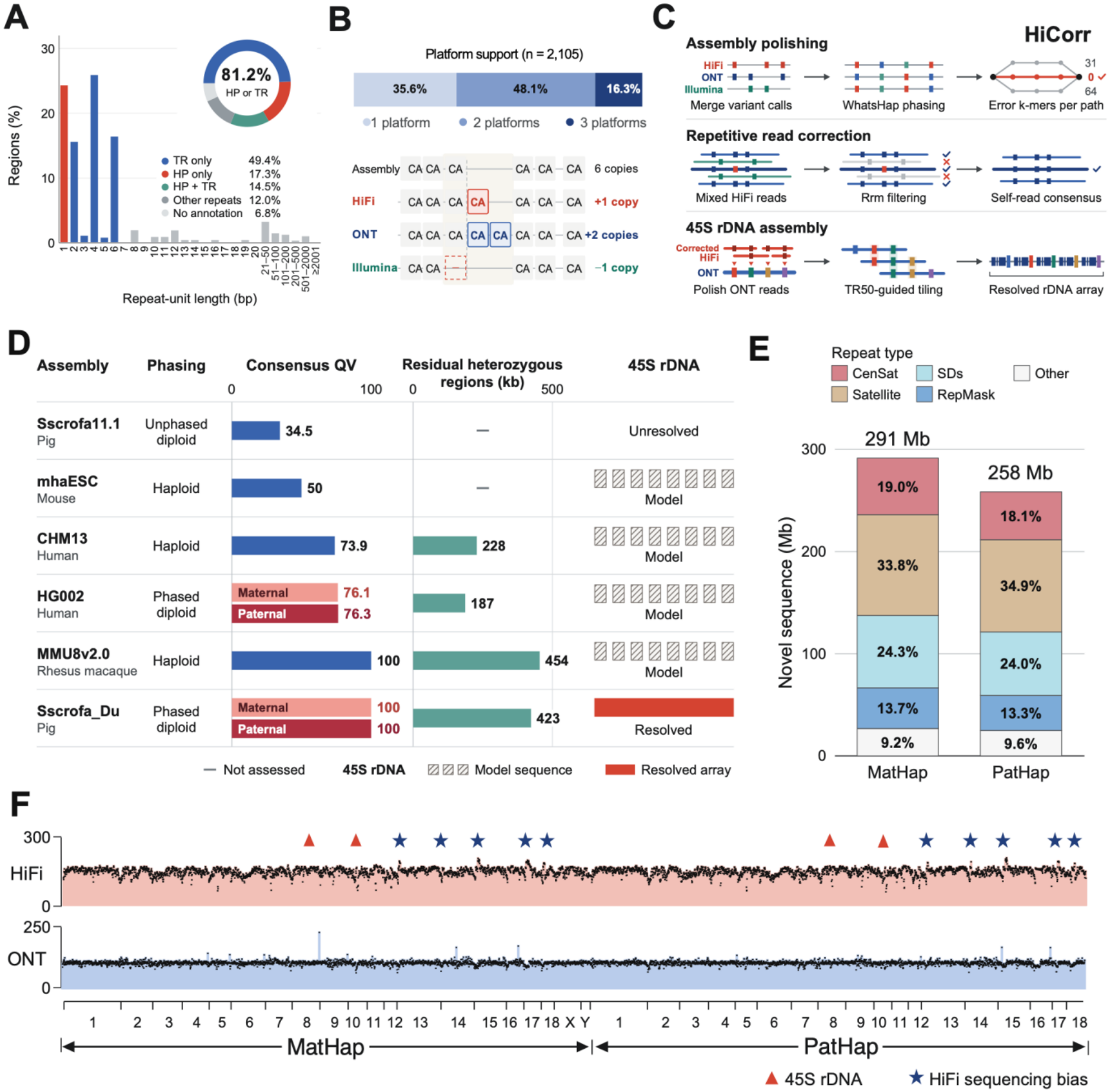
Assembly and evaluation of the complete near-perfect diploid pig genome Sscrofa_Du2.0. (A) Repeat composition of the 1,242 error-associated regions in Sscrofa_Du1.0 (donut chart) and distribution of repeat-unit lengths in homopolymer (HP)- and tandem repeat (TR)-associated regions (bar plot). (B) Proportions of the 2,105 applied correction variants supported by one, two, or all three sequencing platforms (stacked bar, allele frequency [AF] > 0.5), with a schematic illustrating discordant TR copy-number calls among HiFi, ONT, and Illumina. (C) Schematic overview of the three modules of HiCorr. Assembly polishing integrates variant calls from HiFi, ONT, and Illumina, phases variants using WhatsHap,^24^ and prioritizes haplotype-consistent sequence paths with no error k-mers. Repetitive read correction filters mixed HiFi reads and generates consensus sequences from matched reads. The 45S rDNA assembly module uses corrected HiFi reads to polish ultra-long ONT reads and exploits TR50 copy-number patterns to guide read tiling and array reconstruction. (D) Comparison of phasing status, consensus QV, total length of residual heterozygous regions, and 45S rDNA assembly completeness across pig (Sscrofa11.1^23^ and Sscrofa_Du2.0), mouse (mhaESC),^25^ human (CHM13^1^ and HG002^4^), and rhesus macaque (MMU8v2.0)^5^ genome assemblies. Hatched blocks and solid red bars in the 45S rDNA column indicate modeled and resolved sequences, respectively. Dashes indicate metrics that were not assessed. (E) Classification of newly assembled sequences in the maternal and paternal haplotypes of Sscrofa_Du2.0. CenSat, centromeric satellite DNA; Satellite, other satellite DNA; SDs, segmental duplications; RepMask, other repeats masked by RepeatMasker; Other, non-repetitive sequences. (F) Genome-wide HiFi and ONT read depth across Sscrofa_Du2.0. MatHap comprised the 18 maternal autosomes and maternal X chromosome, together with the paternal Y chromosome and mitochondrial genome (MT), which also served as the reference for downstream analyses. PatHap comprised the 18 paternal autosomes. Red triangles indicate 45S rDNA arrays, and blue stars indicate regions exhibiting HiFi sequencing bias (see Figure S6).

The predominance of breakpoint-associated errors among the remaining loci prompted local structural reassessment and reconstruction using additional HiFi (218×) and ultra-long ONT (193×) data (Table S1). Increasing HiFi depth reduced coverage-dropout regions from 13,812 (14.13 Mb) to 137 (0.37 Mb), with gains approaching saturation at ∼90× coverage (Figures S4F and S4G). Ultra-long ONT reads further resolved complex repeats that remained ambiguous despite deep HiFi coverage. Across the chromosome 16 interval encompassing the genome’s largest centromeric region (∼32 Mb), the HiFi-only graph retained more than 153 nodes even at the highest coverage (Figure S4H), whereas adding >60× ultra-long ONT coverage resolved the graph into a single linear path (Figure S4I). For the 45S rDNA arrays, we used HiCorr to polish ultra-long ONT reads with corrected HiFi reads and reconstruct all four arrays through TR50-guided read tiling (Figure 1C, detailed in the next section). Using these complementary data, we resolved the 39 residual error regions together with 56 regions flagged by Genome Continuity Inspector (GCI),^22^ 88 exhibiting heterozygous signals, and 66 showing anomalous coverage (Table S3), yielding the Sscrofa_Du2.0 assembly. The final assembly exhibited uniform read coverage, a GCI of 100, and a QV of 100 (Figures 1D and 1F; Figures S5 and S6). Benchmarking against high-quality reference assemblies from humans and other species demonstrates that the diploid Sscrofa_Du2.0 achieves completeness, continuity and accuracy comparable to the haploid rhesus macaque QV100 genome T2T-MMU8v2.0,^5^ despite being a more complicated diploid phasing challenge (Figure 1D; Table S4).

The completed assembly resolved 291 Mb of maternal and 258 Mb of paternal sequence not represented in the Sscrofa11.1 pig reference genome^23^ (Figure 1E). These newly resolved sequences were dominated by centromeric satellites (19.0% and 18.1% in the maternal and paternal assemblies, respectively), other satellite arrays (33.8% and 34.9%), and segmental duplications (24.3% and 24.0%). The Y chromosome contained the largest proportion of newly resolved sequence (11.54%), followed by chromosome 10 (10.55%), highlighting the contribution of repeat-rich regions to the expanded reference. Resolving both haplotypes exposed substantial structural differences within centromeric and pericentromeric regions. Although their cumulative lengths were similar in the maternal (150.5 Mb) and paternal (154.3 Mb) assemblies, individual telocentric chromosomes exhibited inter-haplotype length differences of up to 22 Mb (Figures S7A and S7C; Table S5). Separately, CENP-A profiling revealed distinct sex-chromosome active centromere architectures, including a Y centromere embedded in noncanonical repetitive sequence rather than a typical centromeric satellite array (Figure S7B).^18^ These findings underscore the value of haplotype-resolved assemblies for capturing the extent and structural diversity of repeat-rich genomic regions.

### A natural barcode reveals the organization and evolution of rDNA arrays

45S rDNA encodes the 18S, 5.8S, and 28S rRNAs and remains among the most challenging regions of mammalian genomes to assemble.^1,4,25^ Three features complicate their assembly: (1) the high sequence identity among tandemly repeated units limits unique read anchoring; (2) individual units span 30-45 kb and form megabase-scale arrays, posing substantial challenges for conventional k-mer-based assembly; and (3) the lack of reliable sequence landmarks makes it difficult to determine the order of individual units within each array.

In pigs, the two 45S rDNA loci reside in repeat-rich regions on the p-arms, near centromeres, of chromosomes 8 and 10^16^ (Figure 2A). To identify sequence landmarks for 45S rDNA assembly, we examined a representative 31.2-kb porcine rDNA unit comprising three rRNA genes (6.94 kb), two internal transcribed spacers (2.89 kb), and an intergenic spacer (IGS, 21.37 kb) (Figure 2B). Near the 5′ end of the IGS, we identified a previously undescribed, GC-rich (82.0%) 50-bp tandem repeat (TR50). Across 371 TR50-containing units, TR50 occupied a conserved position 617–668 bp downstream of 28S (median, 645 bp), yet its copy number ranged from 3 to 137. Among 369 units analyzed, TR50 showed substantially greater length variation (CV, 76.2%) than the remaining IGS (0.83%) or individual rRNA genes (≤1.1%) (Figure 2C). TR50 length correlated strongly with unit length (*r* = 0.989, Figure 2D) and accounted for 80.6% of its variance, as estimated by Shapley decomposition (Figure 2E).

**Figure 2.**
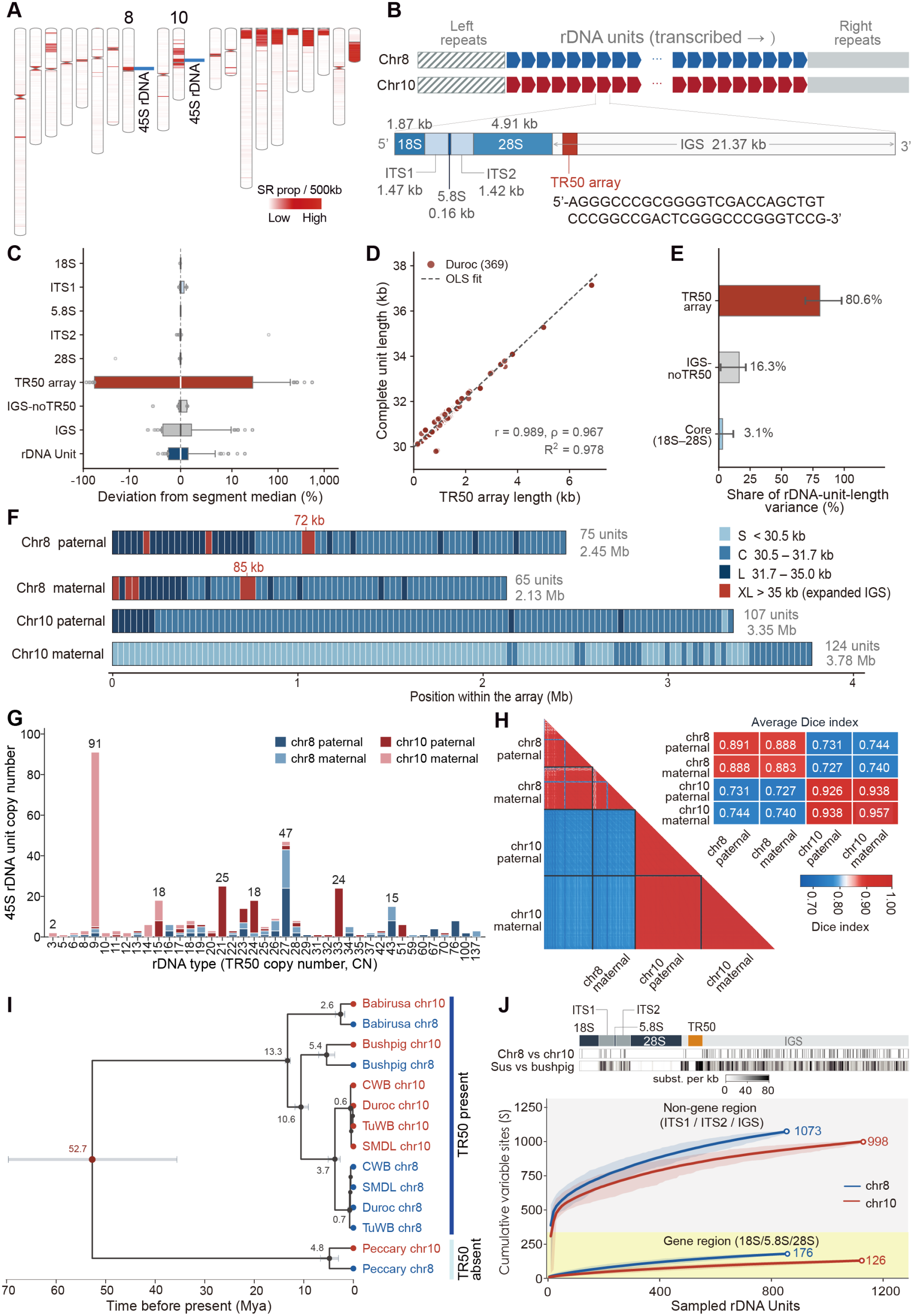
Organization, variation, and evolution of pig 45S rDNA arrays. (A) Chromosomal positions of 45S rDNA (blue bars) on pig chromosomes 8 and 10. Red shading along each chromosome indicates the proportion of repetitive sequence (SR prop) in 500-kb windows (scale, low to high). (B) Top, organization of the chromosome 8 and chromosome 10 rDNA arrays: left repeat flank (hatched), tandem rDNA units transcribed in the same direction (blue, chr8; red, chr10), and right repeat sequence (grey). Bottom, segmentation of a single rDNA unit from 5’ to 3’: 18S (1.87 kb), ITS1 (1.47 kb), 5.8S (0.16 kb), ITS2 (1.42 kb), 28S (4.91 kb), and IGS (21.37 kb). The TR50 array lies within the IGS, downstream of 28S; the 50-bp TR50 sequence is shown below. (C) Deviation of each segment length (18S, ITS1, 5.8S, ITS2, 28S, TR50 array, IGS-noTR50, and IGS) and of the complete rDNA unit from their respective medians, shown on a symmetric log scale (%; *n* = 369 rDNA units in the Sscrofa_Du2.0 genome). Boxes span the 25th–75th percentiles, whiskers the 5th–95th percentiles, and open circles mark outlying units. (D) Relationship between TR50 array length and complete rDNA unit length (*n* = 369 units from the Sscrofa_Du2.0 genome). The red dashed line shows the ordinary least-squares fit; Pearson *r* = 0.989; Spearman *ρ* = 0.967 and *R*^2^=0.978. (E) Shapley decomposition of rDNA unit-length variance: TR50 array, 80.6%; IGS segment outside TR50 (IGS-noTR50), 16.3%; core region (18S–28S), 3.1%. Error bars indicate 95% intervals. (F) Unit-length classes and physical organization of the four Duroc rDNA arrays (chr8 paternal, 75 units, 2.45 Mb; chr8 maternal, 65 units, 2.13 Mb; chr10 paternal, 107 units, 3.35 Mb; chr10 maternal, 124 units, 3.78 Mb). Units are colored as S (< 30.5 kb), C (30.5–31.7 kb), L (31.7–35.0 kb), and XL (> 35 kb, expanded IGS); The two largest XL units have lengths of 72 and 85 kb, respectively. (G) Number of 45S rDNA units (y axis) grouped by rDNA type, defined by TR50 copy number (CN; x axis), colored by array. (H) Pairwise Dice index among the four Duroc rDNA arrays. Lower-left triangle, per-unit pairwise Dice index; upper-right triangle, mean Dice index for each array pair (values shown). Color scale, 0.65–1.00. (I) Time-calibrated tree of both rDNA loci from seven individuals (Babirusa, Bushpig, CWB, Duroc, TuWB, SMDL and Peccary); tips are coloured by chromosome (red, chr10; blue, chr8). The Babirusa–*Sus* calibration is 13.3 Mya (calibration time follows TimeTree^26^), the root is 52.7 Mya, and node labels give ages in Mya (Bushpig–*Sus* 10.6; Bushpig pair 5.4; *Sus* loci 3.7; Babirusa pair 2.6; Peccary pair 4.8; Sus chr10 crown 0.6; Sus chr8 crown 0.7). This calibration is corroborated by our independent estimate (13.8 Mya) using a mutation rate of 3.6 × 10^-9^ per site per generation.^27^ The vertical bar immediately to the right of the tip labels indicates TR50 status at the corresponding rDNA locus: filled dark-blue bar, TR50 present in all 12 suid tips (Babirusa, Bushpig, CWB, Duroc, TuWB and SMDL, chr10 and chr8); pale-blue bar, TR50 absent in both peccary tips. (J) Accumulation of variable sites (S) with increasing numbers of sampled rDNA units for chr8 (blue) and chr10 (red). Shaded bands outline the uncertainty interval around each curve. Non-gene regions (ITS1/ITS2/IGS) accumulate 1,073 (chr8) and 998 (chr10) variable sites; gene regions (18S/5.8S/28S) accumulate 176 and 126, respectively. Top, substitution density (substitutions per kb; grey scale, 0-80) along the rDNA unit for chr8 versus chr10 and for *Sus* versus bushpig.

We herein used TR50 copy-number patterns as natural barcodes to reconstruct rDNA arrays. Using HiCorr, we corrected HiFi reads derived from the rDNA arrays, assigned them to chromosome 8 or chromosome 10 according to chromosome-specific rDNA sequence differences, and grouped the reads of each rDNA unit by TR50 copy number. We next used these labeled reads to polish ultra-long ONT reads while preserving their TR50 copy-number patterns, enabling us to order repeat units through overlapping reads. We reconstructed and resolved all four arrays at single-unit resolution with uniquely spanning reads supporting each junction (Figure 2F). The paternal and maternal arrays contained 75 (2.45 Mb) and 65 (2.13 Mb) units on chromosome 8 and 107 (3.35 Mb) and 124 (3.78 Mb) units on chromosome 10, respectively. All four arrays comprised head-to-tail rDNA units flanked by divergent repeats. TR50 copy-number profiling distinguished 40 unit types, with greater diversity on chromosome 8 and a predominance of a few recurrent types (i.e. CN9) on chromosome 10 (Figure 2G). Homologous arrays exhibited substantially higher sequence similarity (Dice coefficients, 0.888–0.938) than arrays on different chromosomes (0.727–0.744) (Figure 2H).

To trace the evolutionary history of porcine 45S rDNA, we extended our analyses to six additional individuals across Suina, including Chinese, Turkish and Sumatran wild boars, an African bushpig, a babirusa and a peccary. We obtained 20 full arrays (four per individual for three wild boars, the bushpig and the babirusa; 1,967 complete units) together with 437 complete units from the fragmented peccary assembly, for a total of 2,404 complete rDNA units. TR50 was absent from the peccary but present at a conserved position in all examined suids, including the babirusa, suggesting that this repeat architecture arose in the common ancestor of extant Suidae and has been conserved for approximately 13 million years. Within *Sus*, the chromosome 8 and chromosome 10 rDNA sequences each formed a distinct monophyletic clade across individuals, with an estimated divergence time of 3.7 million years (Figure 2I). By contrast, both loci clustered together within each of the other three species. Principal component analysis of rDNA units from both our assemblies and publicly available NCBI pig genome assemblies also showed that units within *Sus* clustered primarily by chromosomal locus rather than by breed (Figure S8).

Given the distinct evolutionary trajectories of the two rDNA loci in *Sus*, we next examined how sequence variation was distributed within the 45S rDNA unit (Figure 2J). To this end, we compared cumulative variable-site curves for the gene and noncoding regions: the gene-region curves plateaued earlier and at much lower values than the noncoding curves. With singletons excluded, the two loci accumulated 2,071 variable sites in noncoding regions versus 302 in rRNA genes (chr8, 1,073 versus 176; chr10, 998 versus 126; Figure 2J, bottom), indicating that sequence divergence between the two *Sus* loci is concentrated in noncoding regions while the rRNA genes remain constrained. Together, these findings identify TR50 copy-number variation as the principal source of rDNA unit-length diversity in pigs and a natural barcode for reconstructing megabase-scale arrays. Comparative analyses across Suina reveal long-term conservation of the TR50 architecture and suggest that concerted evolution operates predominantly within individual rDNA loci in *Sus*.

### Comprehensive gene annotation revealing an expanded functional repertoire

A complete near-perfect genome requires high-fidelity functional annotation. By integrating transcriptome data of PacBio Iso-Seq and strand-specific RNA-seq generated across 21 maternal and 17 embryonic tissues (Figure 3A; Table S6), as well as the existed pig annotation and its closely related species (human, mouse, cattle, sheep, dog), we generated a new annotation (Sscrofa_Du: maternal genome + chrY as reference, also for downstream analysis) of BUSCO^28^ completeness score of 99.6% (Figure S9A). Compared with Sscrofa11.1 (ENSEMBL v113), we identified 24,059 protein-coding genes and 152,577 transcripts (Figures S9B and S9C), including 1,971 newly resolved protein-coding genes (Figure 3B). We further confirmed 61 of 71 previously wrongly annotated genes (PWA) (85.9%) and 125 of 172 previously unannotated (PUA) genes (72.7%) (Figures 3C and 3D) using PacBio Kinnex data; these were further validated by the transcription start sites (TSS) and transcription end sites (TES) data (Figures S9D–S9F and S10). For example, the TATA-box binding protein gene (*TBP*), a highly conserved gene essential for transcriptional regulation and early embryonic development,^29,30^ was incorrectly annotated as a truncated protein-coding gene and a separate long non-coding RNA (Figure S11). In this assembly, *TBP* resolves as a single gene with a large genomic span, a structure fully supported by PacBio Kinnex data, TSS and TES (Figure S12). Further analysis identified an error k-mer at the 3’ end of the falsely designated lncRNA as the ultimate cause (Figure S13).

**Figure 3.**
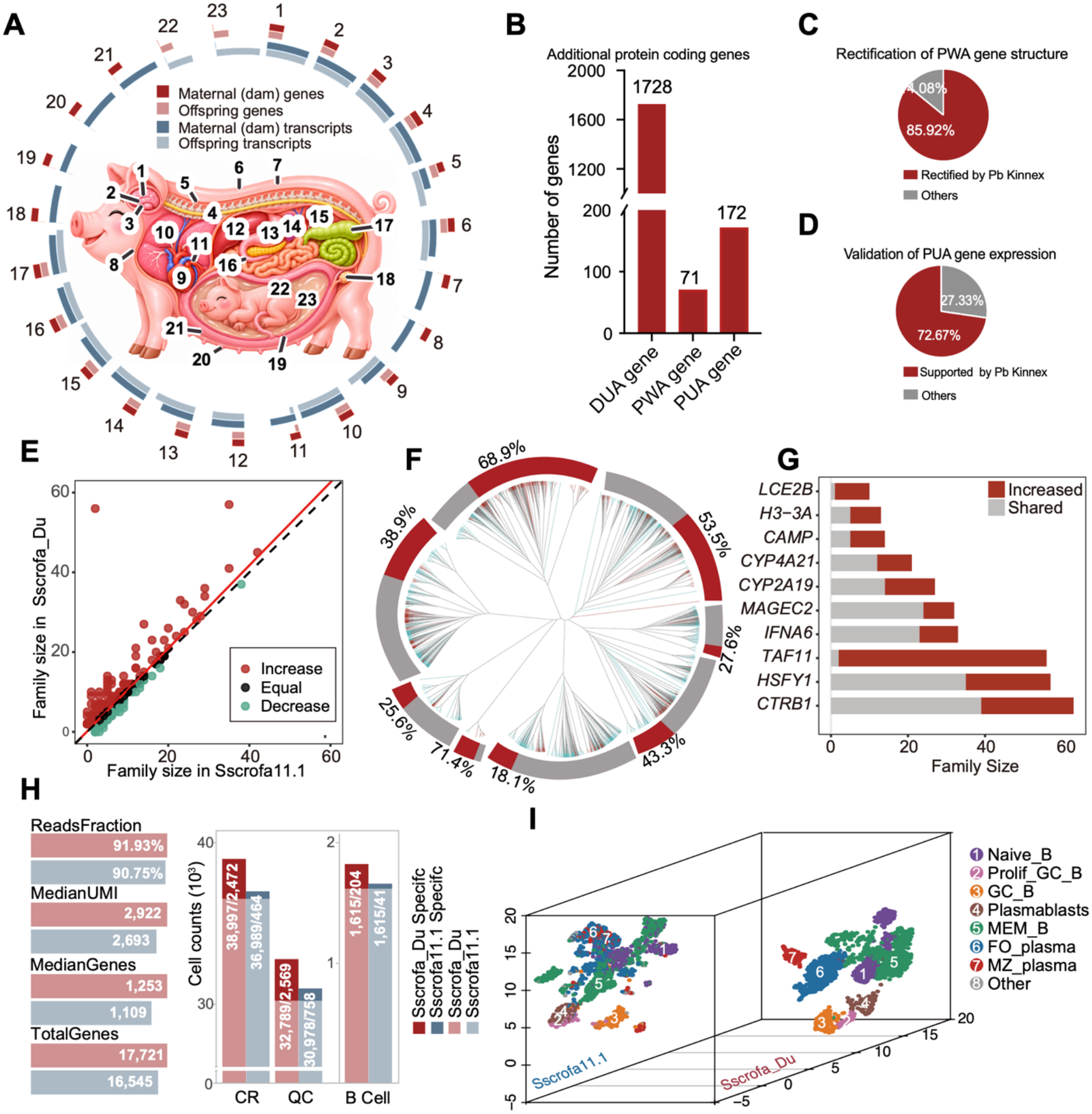
Comprehensive gene annotation and expanded functional repertoire of Sscrofa_Du. (A) Organ schematic of the pig body with circular plot showing the distribution of genes and transcripts across 23 tissues. Tissues: 1. Brain; 2. Hypothalamus; 3. Hypophysis; 4. Spinal cord; 5. Longissimus; 6. Skin, 7. Backfat; 8. Thyroid; 9. Heart; 10. Lung; 11. Blood; 12. Liver; 13. Stomach; 14. Spleen; 15. Kidney; 16. Duodenum; 17. Cecum; 18. Ovary; 19: Endometrium; 20. Breast; 21. Abdominal fat; 22. Pancreas 23. Red testis. (B) Number of additional protein-coding genes identified in Sscrofa_Du, classified as DUA (duplicated and unannotated), PWA (previously wrongly annotated), or PUA (previously unannotated). (C) Validation of PWA gene structures using PacBio Kinnex transcriptome data. (D) Validation of PUA gene expression using PacBio Kinnex transcriptome data. (E) Comparison of gene family sizes between Sscrofa_Du and Sscrofa11.1. Each point represents a gene family; dark red and light green points indicate families with increased and decreased membership in Sscrofa_Du, respectively. Red line, linear fit; black dashed line, reference line (slope = 1, intercept = 0). (F) Phylogenetic tree of olfactory receptor genes divided into 8 subfamilies using 40% average family similarity as threshold. Ribbons display the percentage of novel olfactory genes in each subfamily. (G) Top ten gene families ranked by size difference between Sscrofa_Du and Sscrofa11.1. Red bars indicate increased members; gray bars indicate shared members. (H) Comparison of basic statistical metrics derived from Cell Ranger and manual quality control (QC) between the Sscrofa_Du and Sscrofa11.1 references. (I) The B cell uniform manifold approximation and projection (UMAP) plots generated using Sscrofa11.1 (left) and Sscrofa_Du (right) references.

Our complete near-perfect assembly helps to systematically profile gene family expansions and functional divergence. We identified a net gain of 69 gene families (Figure 3E) relative to Sscrofa11.1. The most dramatic expansions were functional to pig biology and adaptation.^31^ For example, we identified 1,646 functional olfactory receptor (OR) loci, representing 726 additional genes (a 79% increase) compared with the previous Sscrofa11.1 annotation (Figure 3F). Among the eight OR subfamilies, the largest increased from 267 to 410 genes (53.6%). The transcription factor *TAF11*, a typical single-copy gene in human and mouse (Figure S9G), underwent a striking 28-fold amplification—from 2 copies in Sscrofa11.1 to 56 copies in our new assembly (Figure 3G). All 54 newly resolved paralogs cluster within a repetitive region on chromosome 10 (coordinates: 38,412,262 – 38,560,957). Interestingly, this massive expansion was unique to the porcine lineage, suggesting lineage-specific innovation in transcriptional regulation, though functional divergence among paralogs remains to be determined (Figure S14). Similarly, *CDK20*, present as a single copy in Sscrofa11.1, was resolved into 10 differentially expressed tandem paralogs in our assembly (Figures S9H–S9J), with extensive copy number variation between European and Asian breeds suggesting potential functional significance (Figure S9K).

Improved genome annotation may enhance the resolution of single-cell transcriptomic analysis. We therefore evaluated the utility of Sscrofa_Du for B-cell subtyping. Compared to the Sscrofa11.1 reference, the new assembly yielded higher cell assignment rates, increased median UMI (unique molecular identifier) counts, and greater numbers of detected genes and cells (Figure 3H; Table S7). Moreover, Sscrofa_Du enabled finer resolution of B-cell heterogeneity, distinguishing seven distinct subsets (Figures 3I and S15–S17). In particular, it separated plasmablasts from proliferative germinal center (GC) B cells and follicular (FO) from marginal zone (MZ) plasma cells, both of which were poorly resolved using Sscrofa11.1 (Figures 3I and S17). This improved resolution may partly reflect more complete annotation of subtype-specific genes. For example, *SELENOP,* specifically expressed in MZ plasma cells, was newly annotated with strong transcript, TSS, and TES support (Figure S18A). We further compared highly variable genes (HVGs) used for clustering across both references. Of the top 2,000 HVGs, 1,137 were shared between references. Among the 863 specific HVGs to our assembly, 587 passed quality control but ranked outside the top 2,000 in Sscrofa11.1, 144 failed quality control, and 132 were absent from the Sscrofa11.1 annotation. Conversely, the 758 Sscrofa11.1-specific HVGs that passed quality control in this assembly generally ranked higher here than the 587 genes did in Sscrofa11.1 (Figure S18B). This asymmetry underscores the improved genomic resolution and annotation completeness of Sscrofa_Du, directly enhancing its utility for single cell analysis.

### Functional characterization of newly resolved genomic regions

The complete assembly enables more accurate analysis of genomic regions previously missing or incompletely assembled in earlier pig references. Compared with Sscrofa11.1, Sscrofa_Du increased mapping rates by 3.45 percentage points and reduced alignment error rates by 24.91% across 886 short-read datasets, while reducing Mendelian inconsistencies by 50.34% across 45 parent–offspring trios (Figures S19A and S19B; Table S8). Similarly, analysis of 27 HiFi datasets revealed a 21.63% reduction in per-base mismatch rates, improved coverage uniformity, and a 40% reduction in fixed SV calls (Figures S19C and S19D; Table S9). Comparative analysis of both haplotypes of our assembly and six published T2T pig genomes^18–20^ further revealed lower sequence collinearity in newly resolved sequences (NewSeq) than in previously assembled regions, suggesting greater structural diversity within NewSeq (Figure S20). Together, these findings highlight the value of Sscrofa_Du in uncovering previously inaccessible genetic diversity in pigs.

To characterize the regulatory landscape of NewSeq, we integrated four complementary epigenomic profiles spanning 131–151 tissues with the same genetic background, including single-molecule chromatin accessibility (131 tissues), H3K27ac (151 tissues), CTCF (149 tissues), and H3K27me3 (141 tissues). Across all NewSeq regions, 16.05% was covered by Fiber-seq-inferred regulatory elements (FIREs),^32^ whereas 2.92%, 2.05%, and 1.52% were marked by H3K27me3, H3K27ac, and CTCF, respectively (Figure 4A). Notably, FIREs covered substantial fractions of segmental duplications and centromeric satellites, uncovering chromatin accessibility within genomic compartments that have historically been poorly characterized.^33^ A prominent example was the newly resolved rDNA array on chromosome 10, where FIREs exhibited periodic enrichment across all tandem repeat units, with a recurrent peak approximately 4.9 kb upstream of the 18S rRNA gene (mean coverage, 44.6%) (Figure S21). Beyond repetitive regions, a newly resolved locus on chromosome 1 harboring six interferon (*IFN*) family genes exhibited extensive chromatin accessibility and diverse epigenomic signatures across tissues (Figure 4B). These observations substantially extend the annotated regulatory landscape of the pig genome into previously unresolved sequence.

**Figure 4.**
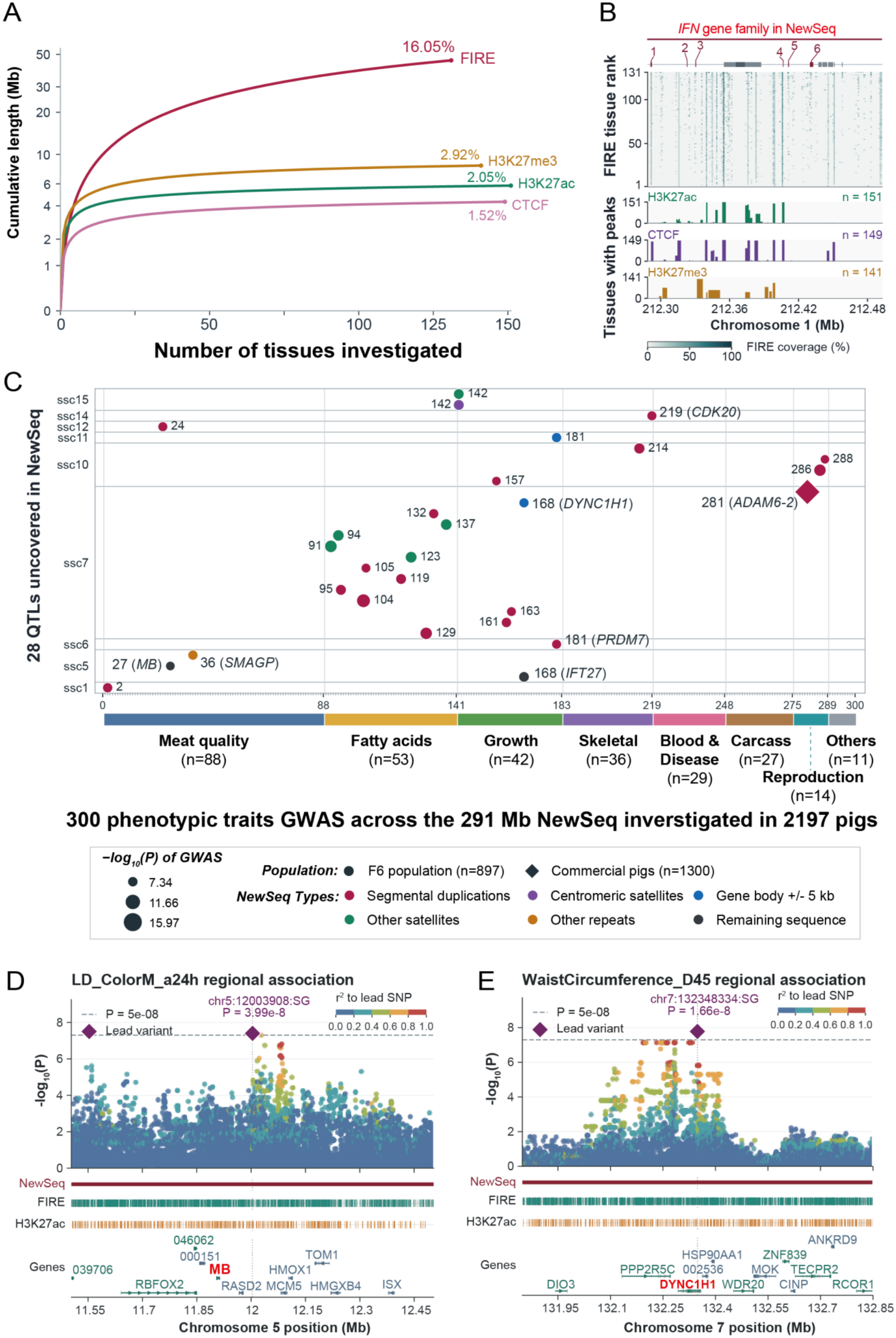
Regulatory landscape and phenotypic associations of the newly resolved genomic sequences in Sscrofa_Du. (A) Cumulative genomic coverage of four epigenomic features within NewSeq with increasing numbers of tissues. For each tissue number, the expected coverage was calculated across possible tissue combinations, with overlapping regions counted only once. Percentages indicate the proportion of total NewSeq length covered by each feature. (B) Chromatin accessibility and epigenomic landscape of a newly resolved region harboring six interferon (*IFN*) family genes on chromosome 1. The heatmap shows Fiber-seq-inferred regulatory elements (FIREs) coverage across 131 tissues, and the tracks below indicate the number of tissues with overlapping H3K27ac, CTCF, and H3K27me3 peaks at each genomic position. The six IFN family genes are numbered in red. (C) Distribution of 28 QTLs with lead variants located within NewSeq, identified through GWAS of 300 phenotypic traits in 2,197 pigs, including 897 pigs from the F6 population and 1,300 commercial pigs. Traits are grouped into eight phenotypic categories. Symbol size represents the association significance (−log₁₀ *P*), shape indicates the population, and color denotes the sequence category of NewSeq harboring the lead variant. Numbers indicate trait identifiers, with selected candidate genes shown in parentheses. (D) and (E) Regional association plots for longissimus dorsi muscle redness (a*) at 24 h postmortem near *MB* gene (D) and waist circumference at 45 days of age near *DYNC1H1* gene (E). Lead variants are indicated by purple diamonds, and surrounding variants are colored according to their linkage disequilibrium (*r²*) with the lead variant. Horizontal dashed lines indicate the genome-wide significance threshold (*P* = 5 × 10^-8^). Tracks below show NewSeq, FIREs and H3K27ac, and annotated gene models, with candidate genes highlighted in red.

We next investigated the contribution of NewSeq to gene expression regulation by integrating whole-genome sequencing and matched RNA-seq data from skeletal muscle and liver of 792 and 801 F6 pigs, respectively. We identified 1,190 and 1,583 lead expression-associated variants (eVariants) within NewSeq, accounting for 4.73% and 5.25% of all lead eVariants and associated with the expression of 1,055 and 1,388 genes, respectively (Table S10). Conversely, 626 eGenes overlapping NewSeq were associated with 1,703 distinct lead eVariants across the two tissues, with nearly half of these eGenes shared between tissues and near-complete concordance in allelic effect direction among shared eVariant–eGene pairs. Functional enrichment of annotatable NewSeq eGenes highlighted olfactory signaling and lipid metabolism. Notably, 337 cis associations placed both the lead eVariant and the entire target gene within the same newly resolved interval, including associations involving transcription factors (*TFCP2* and *POU6F1*) and chromatin regulators (*EHMT1*) (Figure S22). These findings highlight the contribution of newly resolved sequences to the genetic regulation of gene expression.

To elevate the Sscrofa_Du’s application value, we performed systematic genome-wide association studies (GWASs) for up to 300 detailedly phenotyped traits across two populations comprising 897 mosaic F6 pigs and 1,300 commercial purebred boars. Among the newly assembled 291 Mb sequences, 1,264,187 SNPs and indels were found and 28 significant QTLs were identified, spanning diverse phenotypic categories, including meat quality, fatty acid composition, growth, skeletal development, and reproduction (Figure 4C). These lead variants were distributed across multiple sequence classes, particularly segmental duplications. Integration with molecular profiling data provided additional functional annotation for eight of these QTLs through overlap with chromatin features. For example, a lead variant near the *MB* gene (chr5:12,003,908; *P* = 3.99 × 10⁻⁸) was associated with muscle redness at 24 h postmortem and overlapped H3K27ac peaks in 12 tissues (Figure 4D). Another lead variant within *DYNC1H1* (chr7:132,348,334; *P* = 1.66 × 10⁻⁸) was associated with waist circumference at 45 days of age and overlapped FIRE and H3K27ac peaks in multiple tissues (Figure 4E). Notably, the strongest association within NewSeq was found to be the *ADAM6-2* locus with sperm motility (Figure 4C), an important complex male fertility trait which was unable to discover any genetic loci in all previous GWAS investigations. Collectively, these analyses uncover a previously inaccessible layer of genetic and regulatory variation, extending our understanding of the genetic architecture of complex traits beyond the boundaries of conventional reference genomes.

### A newly resolved duplicated gene *ADAM6-2* associated with sperm motility

Given the strongest association between the newly resolved *ADAM6-2* locus and sperm motility, we further investigated its genetic and functional basis. Sperm motility is a key determinant of male fertility and reproductive efficiency in pig breeding.^34^ Despite its high heritability in pigs (*h²* = 0.53–0.58), previous GWAS using Sscrofa11.1 failed to identify any genome-wide significant loci (Figures 5A and S23; Table S11), leaving much of its genetic basis unresolved. Using our assembly as the reference, GWAS in 357 boars (Pop1) identified a major QTL on chromosome 7, with the lead SNP reaching genome-wide significance (*P* = 2.44 × 10^-26^; Figure 5A; Table S12). This association was independently replicated in two additional cohorts comprising 574 boars (Pop2, *P* = 4.78 × 10^-16^; Figure 5A) and 369 boars (Pop3, *P* = 3.53 × 10^-9^; Figure S23). Comparative genomic analysis revealed that the QTL region was fragmented across three unordered contigs in Sscrofa11.1, with assembly breakpoints concentrated within segmental duplications. This fragmentation likely obscured the association signal, highlighting the importance of resolving complex genomic regions for identifying the genetic determinants of economically important traits (Figure S24).

**Figure 5.**
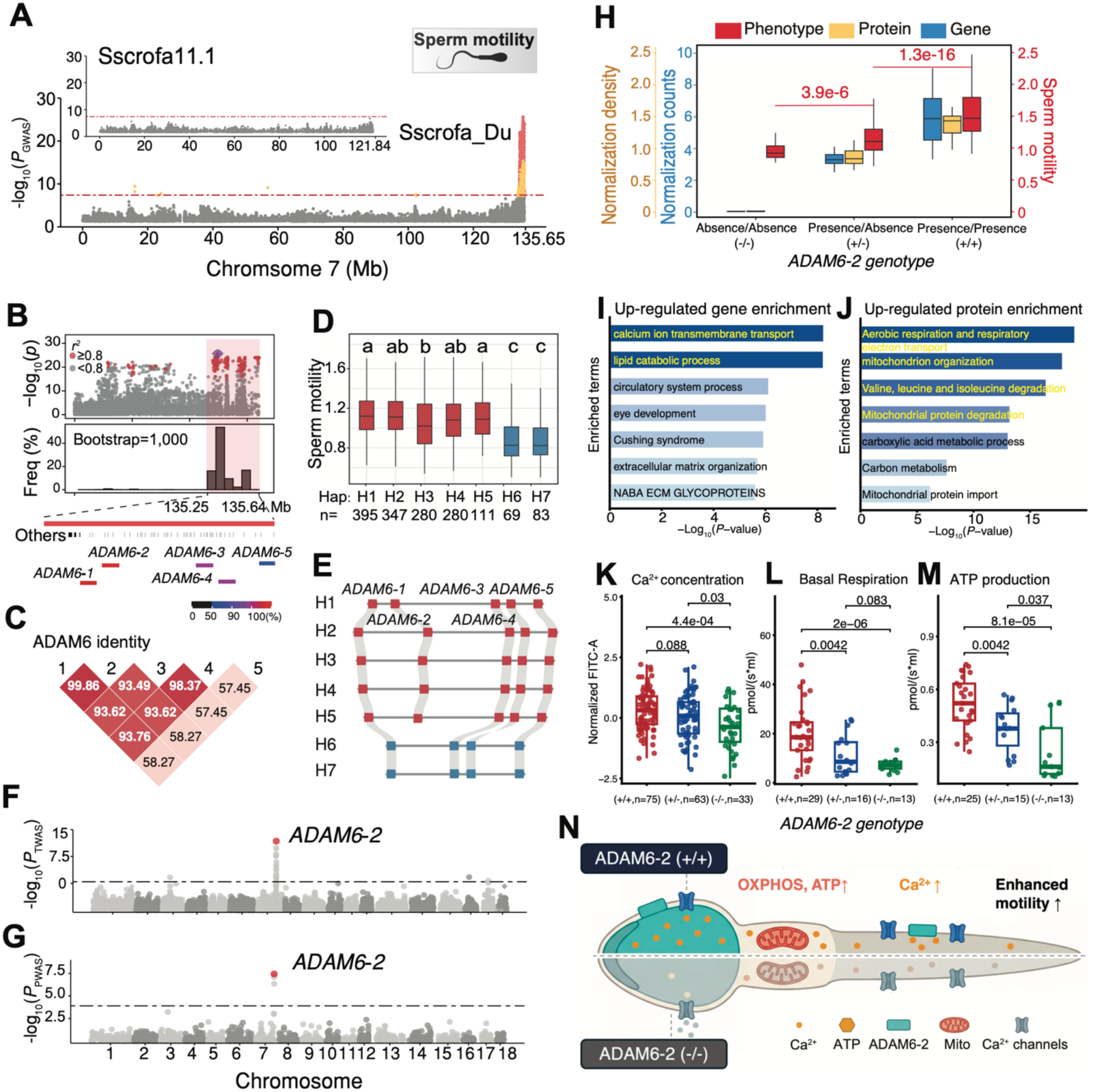
Genetic dissection of sperm motility based on the Sscrofa_Du. (A) GWAS Manhattan plots for sperm motility on chromosome 7 using Sscrofa11.1 (top) and Sscrofa_Du (bottom) as reference genomes in the Pop1 and Pop2, two independent cohorts of purebred Duroc, Yorkshire, and Landrace boars. The genome-wide significance threshold was set at 5 × 10⁻⁸. Loci that exceeded this threshold were denoted as red and yellow points in the Pop1 and Pop2, respectively. (B) Determination of the QTL confidence interval (135.25-135.64 Mb) by 3 -log_10_(*P*) drop-off (upper panel) and bootstrap (middle panel, n = 1,000) methods. The bottom panel shows protein-coding gene annotations within the QTL interval: five *ADAM6* paralogs are color-coded by sequence identity (see scale bar), whereas other genes from the *IGH* cluster and 17 uncharacterized genes are indicated by black bars. (C) Heatmap showing pairwise amino acid sequence identity among the five ADAM6 paralogs. (D) Comparison of haplotype effects on sperm motility within the QTL interval. Haplotypes H1–H5 (designated as the Q haplotype; red box) exhibit significantly higher sperm motility than haplotypes H6–H7 (q haplotype; blue box). Statistical differences among the seven haplotypes are indicated by different letters (Tukey’s HSD multiple-comparison test, *P* < 0.05). Haplotype counts are shown below each boxplot. (E) Collinearity of HiFi-based assembled sequences across seven distinct haplotypes. H1–H5 carry five *ADAM6* copies including *ADAM6-2* (red), whereas H6–H7 carry four *ADAM6* copies lacking *ADAM6-2* (blue). (F–G) The Manhattan plots show TWAS (F) and PWAS (G) results for sperm motility across testis, epididymis, and sperm. Each dot represents a tested gene. *ADAM6-2* is highlighted as the top-associated gene (red). (H) Boxplots showing RNA expression levels (blue), protein levels (yellow), and phenotypic values (red) among individuals with different *ADAM6-2* genotypes (Absence/Absence:-/-, Presence/Absence:-/+, Presence/Presence: +/+). *P*-values from statistical comparisons of phenotype are indicated (*t*-test). (I–J) Functional enrichment of genes upregulated in the testes (I) and proteins more abundant in sperm (J) of *ADAM6-2* +/+ boars relative to −/− boars (I, n = 17 and 10, respectively; J, n = 8 per genotype). (K–M) Intracellular free Ca²⁺ levels in sperm measured by Fluo-4 AM fluorescence (K), basal respiration (L) and ATP production (M) measured using Oroboros O2k high-resolution respirometry across the three *ADAM6-2* genotypes: Presence/Presence (+/+), Presence/Absence (+/-), and Absence/Absence (-/-). P values above comparisons were calculated using two-tailed Welch’s *t* tests. (N) Hypothetical model for the role of *ADAM6-2* in sperm motility. The presence of *ADAM6-2* is associated with higher cytosolic Ca²⁺ and increased mitochondrial respiration, supporting greater mitochondrial energy output and sperm motility.

Fine-mapping narrowed the QTL to a 390-kb interval (135.25-135.64 Mb) harboring the *IGH* cluster, 17 uncharacterized genes and five *ADAM6* paralogs (Figure 5B). ADAM6, a member of the A Disintegrin and Metalloprotease (ADAM) family, is testis-specific and essential for male fertility (Figures S25 and S26).^35,36^ In pigs, *ADAM6* expression was restricted to the testes after sexual maturity (>150 days) (Figures S25 and S26). Single-cell RNA sequencing further revealed that *ADAM6* was specifically expressed in elongating spermatids and spermatozoa (Figures S27 and S28), suggesting a functional link to sperm physiology. However, the first four *ADAM6* paralogs lie within an SD-rich region and share extreme sequence similarity (93.49-99.86% identity; Figure 5C), precluding accurate short-read mapping and paralog resolution and thus complicating identification of the causation.

To clarify, we performed haplotype analysis, which revealed seven major haplotypes in the first two cohorts, with haplotypes 6 and 7 associated with significantly lower sperm motility (Figure 5D). Targeted de novo assembly of the seven haplotypes using ∼30× PacBio HiFi reads confirmed that these low-motility haplotypes share a common absence of *ADAM6-2* (Figure 5E; Table S13). Population-scale genotyping of presence/absence variation (PAV) for the five *ADAM6* paralogs using a single unique k-mer-based approach confirmed that only the PAV of *ADAM6-2* was significantly associated with sperm motility (*P* = 9.2 × 10^-14^; Figure S29).

The evidence of *ADAM6-2* as a potential candidate was further enhanced by transcriptomic and proteomic analyses. A total of 372 RNA-seq and 85 proteomic datasets from 372 harvested male reproductive tissues, including testes, epididymides, and sperm were collected (Tables S14 and S15). Transcriptome-wide (TWAS, *P* = 1.76 × 10^-13^) and proteome-wide (PWAS, *P* = 4.16 × 10^-8^) association analyses consistently identified *ADAM6-2* as the top gene among all expressed genes (Figures 5F and 5G; Tables S16 and S17): its mRNA and protein abundance were strongly correlated with sperm motility (QTT_gene in testis *P* = 6.0 × 10^-6^, *R* = 0.48; QTP_protein in sperm *P* = 2.0 × 10^-6^, *R* = 0.67; Figure S30). The GWAS signal also showed strong colocalization with both the expression QTL (eQTL, *PPH₄* = 0.89) and protein QTL (pQTL, *PPH₄* = 0.78, Figure S30) of *ADAM6-2*. Boars homozygous for *ADAM6-2* absence (−/−) had no detectable *ADAM6-2* transcripts and protein and showed lower sperm motility than boars homozygous for its presence (+/+) (Figure 5H). Extending these findings to on-farm performance, we analyzed farrowing records from 6,138 sows mated to 112 boars and found a positive association between the presence of *ADAM6-2* in boars and the number of healthy piglets per litter (*P* = 0.014, Figure S31). Collectively, these data implicate the *ADAM6-2* PAV as a strong candidate variant underlying variation in sperm motility in pigs.

To investigate the biological processes associated with *ADAM6-2* variation, we compared testicular transcriptomes and sperm proteomes between *ADAM6-2* presence (+/+) and absence (−/−) homozygotes. Calcium ion transmembrane transport emerged as the most enriched biological process among genes upregulated in the testes of +/+ individuals (Figure 5I; Table S18). These genes were involved in multiple aspects of calcium homeostasis, including Ca²⁺ influx, intracellular Ca²⁺ release, and mitochondrial Ca²⁺ transport (Figure S32A). In parallel, proteins more abundant in sperm from +/+ sperm boars were predominantly enriched in mitochondrial respiration, electron transport, and energy production, including respiratory chain complex I components and tricarboxylic acid (TCA) cycle enzymes (Figures 5J and S32B; Table S19). These complementary molecular signatures implicated calcium signaling and mitochondrial energy metabolism in the association between *ADAM6-2* and sperm motility.^37^

Further evidence for this functional link came from co-immunoprecipitation analysis, which identified several candidate ADAM6-2-interacting proteins involved in mitochondrial metabolism (ACO2, PDHA1, and PDHB) and calcium-dependent signaling (PPEF1) (Figure S33). Consistent with these molecular findings, Fluo-4 AM imaging^38^ revealed higher intracellular Ca²⁺ levels in +/+ sperm than in −/− sperm (Figure 5K). High-resolution respirometry^39^ further revealed elevated basal mitochondrial respiration in +/+ individuals compared with both heterozygotes and −/− homozygotes, accompanied by increased ATP production (Figures 5L and 5M). These results hypothesized a model that ADAM6-2 likely amplifies localized calcium signaling to accelerate mitochondrial respiration, thereby generating the essential ATP output that drives the enhanced motility of sperm.^40^

### Evolutionary coupling of *ADAM6-2* and immunoglobulin genes

Having identified *ADAM6-2* as the lead candidate gene for sperm motility, we traced its evolutionary origin using 39 genome assemblies spanning Suina. Comparative analysis revealed a stepwise expansion of the *ADAM6* family, with *ADAM6-5* conserved across all examined lineages and successive duplications giving rise to five distinct paralogs in *Sus scrofa* (Figures 6A and S34). *ADAM6-2* arose through duplication of *ADAM6-1*, with which it shares 99.86% coding sequence identity. Sequence divergence between the duplicated regions in Sumatran wild boar dated the duplication to approximately 0.96 Mya (95% Poisson interval, 0.64–1.39 Mya), consistent with an origin in the common ancestor of *Sus scrofa*.^27^ To assess its distribution at the population level, we genotyped *ADAM6-2* using copy-specific k-mers in short-read whole-genome sequencing data. *ADAM6-2* was absent from all 37 individuals of eight other suid species but was present in the Sumatran wild boar and in 812 of 945 (86%) *Sus scrofa* individuals across Asian and European populations (Figure 6A; Table S20).

**Figure 6.**
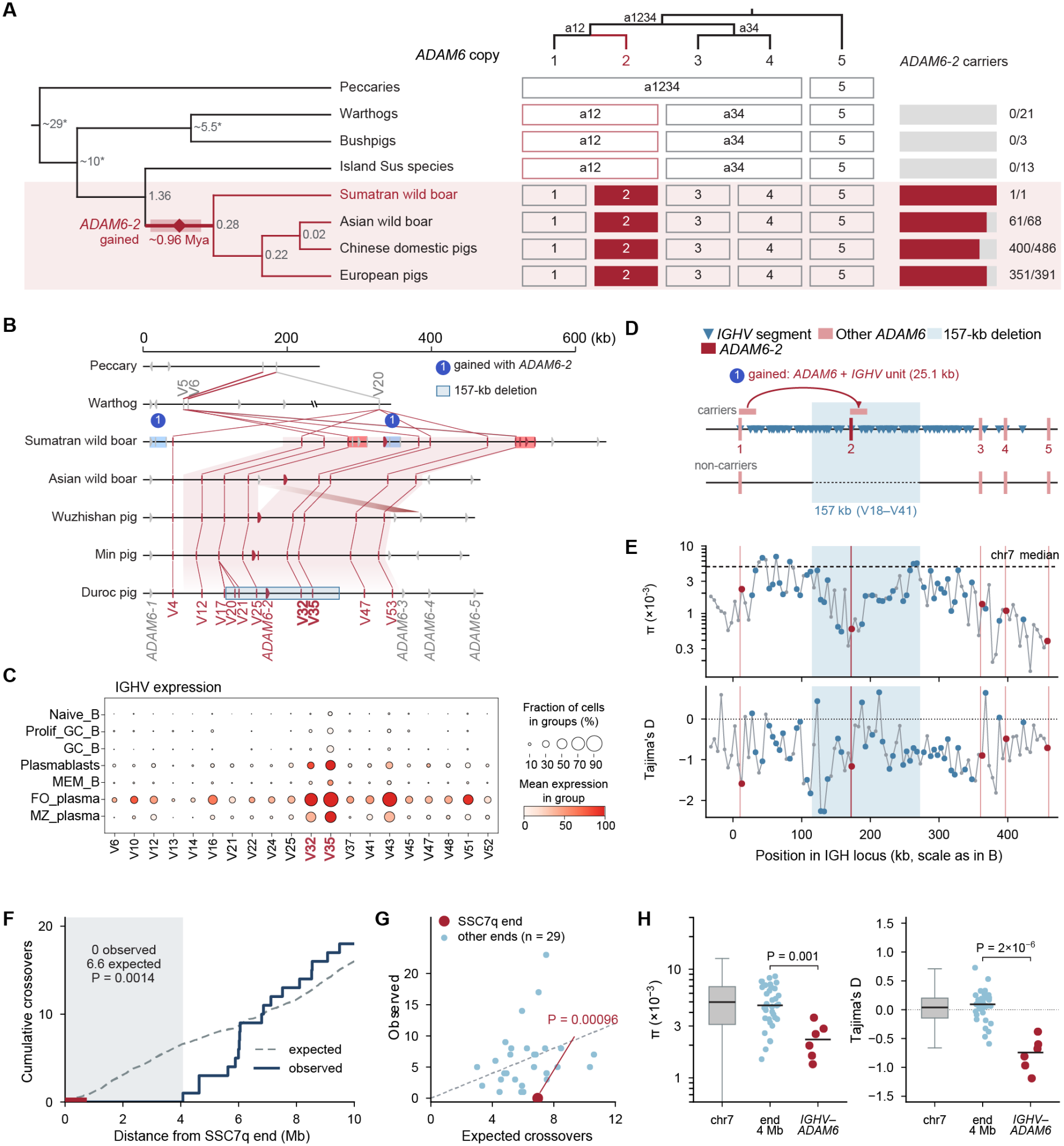
*ADAM6-2* arose within the *IGHV* cluster and is co-inherited with linked *IGHV* segments. (A) *ADAM6* copy content and *ADAM6-2* carriers across Suina. Left, species relationships (branch lengths not to scale). Node ages (Mya) within *Sus* follow Zhang et al.^27^ For earlier estimates, see Frantz et al.^42^ Nodes marked with an asterisk were dated using fossil-calibrated molecular estimates.^43^ The diamond marks the duplication of the ancestral *ADAM6-1/2* copy that produced *ADAM6-2*, dated from the 28 differences between the two units in the Sumatran wild boar assembly and scaled to a *Sus–Phacochoerus* split of 9.9 Mya (point, 0.96 Mya; bar, 95% Poisson interval, 0.64–1.39 Mya). Middle, *ADAM6* copies in each group; a12, a34 and a1234 denote single ancestral copies of *ADAM6-1/2*, *ADAM6-3/4* and *ADAM6-1* to *ADAM6-4*. The tree above the columns shows the relationships among the five copies. Right, individuals carrying *ADAM6-2* out of those genotyped. Shading, *Sus scrofa*. (B) Synteny of *IGHV* segments and *ADAM6* copies from the peccary (*Catagonus wagneri*) and the warthog (*Phacochoerus africanus*) to *Sus scrofa* (Sumatran wild boar; Asian wild boar; Wuzhishan pig; Min pig; our Duroc pig). Lines trace three lineages of *IGHV* segments; shaded boxes on the Sumatran wild boar row mark two *ADAM6* expansion events, and the blue circle numbered 1 marks the unit duplicated with *ADAM6-2*. Triangles, *ADAM6* genes; vertical lines, V segments. The blue box on the Duroc row marks the 157-kb segment deleted in haplotypes that lack *ADAM6-2* (D). (C) Expression of the top 20 *IGHV* segments across B cell subsets. Dot size, fraction of cells expressing the segment; colour, mean expression. V17 and V20 (identical to V21), V4 (identical to V35) and V53 (identical to V25) are not shown. (D) The *IGHV–ADAM6* array at the SSC7q end, on the scale of (B). Triangles, *IGHV* segments; bars, *ADAM6* copies (*ADAM6-2* in dark red). Upper line, a haplotype that carries *ADAM6-2*; the arc (blue circle numbered 1) links *ADAM6-2* and its adjacent *IGHV* segment to the 25.1-kb unit containing *ADAM6-1* from which they were duplicated. Lower line, haplotypes that lack *ADAM6-2*; the blue band marks the 157-kb segment (V18–V41), which removes *ADAM6-2* together with 24 *IGHV* segments (Figure S35). (E) Nucleotide diversity (*π*, × 10⁻^3^) and Tajima’s D in 5-kb windows across the interval in (D), in the 26 haplotypes that carry *ADAM6-2*. Dark red points, windows containing an *ADAM6* copy; blue points, windows containing an *IGHV* segment. Dashed line, chromosome 7 median π of 100-kb windows in carrier haplotypes. (F) Cumulative crossovers in sperm HiFi reads from six boars within 10 Mb of the SSC7q end. Dashed line, expectation at the chromosome 7 rate (0.61 cM/Mb). No crossover occurred in the terminal 4.07 Mb (shaded), which contains the *IGHV–ADAM6* array (red bar) and where 6.6 crossovers were expected (P = 0.0014, exponential waiting-distance test). (G) Observed against expected crossovers in the terminal 4.07 Mb of the 30 autosomal ends with at least 100 Mb of informative read sequence; the centromeric ends of the six acrocentric chromosomes (SSC13 to SSC18) did not reach this threshold. Expectations use the pooled rate of the other ends (0.64 cM/Mb). Dashed line, y = x. P, probability of no crossover from the chromosome end to the first observed crossover. (H) π (× 10⁻³) and Tajima’s D in 100-kb windows in the *ADAM6-2*-carrying haplotypes (median 22 per window) for the rest of chromosome 7 (n = 1,285; box, interquartile range; whiskers, 1.5 × interquartile range), the rest of the crossover-free terminal 4.07 Mb (n = 35) and the *IGHV–ADAM6* array (n = 6). Bars, medians. *P* values, two-sided Mann–Whitney tests between the last two groups; adjacent windows are not independent.

Comparative synteny across seven Suina genomes suggested that *ADAM6* expansion was accompanied by the amplification of neighboring immunoglobulin heavy-chain variable (*IGHV*) gene segments (Figure 6B) with all 58 *IGHV* segments positioned between *ADAM6-1* and *ADAM6-5*. Single-cell transcriptomic analysis revealed that V32 and V35, two *IGHV* segments adjacent to *ADAM6-2*, were among the most highly expressed *IGHV* segments in plasmablasts and plasma cells (Figure 6C). Examination of the duplication boundaries revealed that *ADAM6-2* and an adjacent *IGHV* segment formed a 25.1-kb unit sharing 99.5% sequence identity with the corresponding *ADAM6-1–IGHV* unit, indicating that they were duplicated together. Natural deletions removed *ADAM6-2* together with its neighbouring *IGHV* segments. Among 35 assembled haplotypes, 9 lacked *ADAM6-2*, including six that shared a 157-kb deletion spanning V18–V41 with identical breakpoints, and three that carried complex rearrangements (Figure 6D and S35).

Given the widespread occurrence of *ADAM6-2* in wild and domestic pigs, we investigated whether the surrounding region bore signatures of recent positive selection. Across the 26 haplotypes carrying *ADAM6-2*, reduced nucleotide diversity (π = 5.9 × 10^-4^ in the 5-kb window containing *ADAM6-2*, versus 4.9 × 10^-3^ for chromosome 7) and negative Tajima’s D (−1.16) extended throughout the *IGHV–ADAM6* array, consistent with a recent selective sweep (Figure 6E). The extent of this signal prompted us to investigate whethe*r ADAM6-2* and neighboring *IGHV* segments are inherited together. Using sperm HiFi reads from six boars heterozygous at the *ADAM6-2* locus (+/−), we detected 199 crossovers along chromosome 7, none of which occurred within the terminal 4.07 Mb encompassing *ADAM6-2*, despite 6.6 expected (P = 1.4 × 10^-3^; Figure 6F). By contrast, 18 crossovers occurred in the adjacent 5.9 Mb. Among autosomal chromosome ends examined, SSC7q was the only one without a detectable crossover in its terminal 4.07 Mb (*P* = 9.6 × 10^-4^; Figure 6G), indicating pronounced suppression of male meiotic recombination across this region.

Because reduced recombination can decrease genetic diversity through linked selection,^41^ we next asked whether recombination suppression alone could explain the observed diversity pattern. Outside the *IGHV–ADAM6* array, the terminal 4.07-Mb region exhibited nucleotide diversity and Tajima’s D comparable to those across the remainder of chromosome 7 (*P* = 0.71 and 0.29, respectively). In contrast, the array exhibited significantly lower nucleotide diversity (median π in 100-kb windows, 2.26 × 10^-3^ versus 4.65 × 10^-3^, *P* = 0.001) and more negative Tajima’s D (−0.74 versus 0.09, P = 2 × 10^-6^) than the surrounding low-recombination region (Figure 6H). Five of the six windows within the array had lower Tajima’s D values than all 35 surrounding windows. These localized signatures are consistent with a recent increase in the frequency of the *ADAM6-2*-carrying haplotype. Together, the co-duplication, recurrent co-deletion, and tight genetic linkage of *ADAM6-2* and neighboring *IGHV* segments indicate that they are inherited as a single unit, resembling a reproduction–immunity superlocus.

## DISCUSSION

While T2T mammalian genome assemblies become practical, the organization of rDNA arrays and the functional contributions of newly resolved complex regions remain insufficiently characterized. Here, we generated Sscrofa_Du2.0, the first complete near-perfect diploid genome assembly of a non-primate mammal, from a naturally heterozygous male pig. This work has been built on a multi-year effort that completed a telomere-to-telomere–level Y chromosome assembly for this individual in 2022, released Sscrofa_Du1.0 (QV 68.6 at k-mer 31) in 2025, and reached the present QV of 100 and GCI score of 100, specifically for the first in mammals, with all its rDNA completely assembled, followed by systematic epigenetic and genetical dissection of the novel assembled 291 Mb sequences in 2026. By exploiting endogenous TR50 copy-number variation, we reconstructed four megabase-scale 45S rDNA arrays and revealed distinct patterns of rDNA organization and evolution across Suina suborder. Improved genome annotation and extensive multi-omics profiling further revealed the functional diversification of duplicated genes and the regulatory potential of newly resolved sequences. Integrating these resources with population-scale genetic analyses uncovered previously hidden associations with complex traits, exemplified by the lineage-specific duplication of *ADAM6-2* and its association with sperm motility.

The recent completion of the rhesus macaque reference T2T-MMU8v2.0 demonstrated that an estimated QV of 100 could be achieved in a nearly homozygous genome.^5^ Extending this level of accuracy to a naturally heterozygous diploid genome presents an additional challenge, as sequence differences that distinguish haplotypes and closely related paralogs can be mistaken for sequencing errors during polishing.^4,6^ By combining mother–son duo phasing with HiCorr, we achieved an estimated QV of 100 (k = 31) for both haplotypes of Sscrofa_Du2.0. However, the extent to which this estimate reflects true assembly accuracy remains uncertain. K-mer-based QV estimates can overlook repeat expansions or collapses and loss of heterozygosity.^4^ Residual heterozygous calls can help identify potential repeat collapses, although they may also arise from genuine germline variation.^6^ Indeed, regions containing such calls spanned 454 kb in T2T-MMU8v2.0 and 423 kb in Sscrofa_Du2.0. We also observed limitations of GCI, another widely used measure of assembly continuity. At the chromosome 14 centromere and the chromosome 10 rDNA arrays, GCI flagged potential assembly breaks despite uniform read coverage and no detectable residual heterozygosity, possibly owing to ambiguous read mapping within long, highly similar repeats (Figure S5).^14,22^ As mammalian genome assemblies approach QV100, identifying and validating the remaining errors may become as challenging as correcting them. Comprehensive evaluation of these assemblies will require independent measures of consensus accuracy, structural integrity, and haplotype consistency.

Recovering complete 45S rDNA units is the first step toward reconstructing an array. Of 94 published pig genome assemblies, 53 (56.4%) yielded at least one complete rDNA unit. We recovered 1,202 full-length units, yet their order within arrays remained largely unknown. Human telomere-to-telomere references face a similar challenge, with several rDNA arrays represented by gaps or modeled sequences.^1,4^ A recent study used prime editing to introduce synthetic barcodes into human rDNA arrays to facilitate their reconstruction.^44^ In pigs, we found that naturally occurring TR50 copy-number variation can serve as a positional barcode directly in unmodified genomic DNA. Although individual copy numbers recurred, their combinations across successive units allowed us to order overlapping ultra-long reads. We reconstructed and resolved all four 45S rDNA arrays unit by unit.

The evolutionary conservation of rRNA genes contrasts with the structural diversity of the arrays that encode them. Chromosome-specific variation has been documented in mammalian rDNA^45^ and human D4Z4 macrosatellites,^46^ yet the evolutionary persistence of such variation in mammalian rDNA remains poorly understood. In *Sus*, we traced the divergence of the chromosome 8 and chromosome 10 rDNA lineages to approximately 3.7 million years ago, substantially predating the diversification of the sampled lineages within each locus (Figure 2I). Our findings suggest that chromosome-specific rDNA lineages can persist over millions of years despite strong conservation of the rRNA genes. The two porcine loci also differed in repeat-unit organization: similarly sized units formed extended blocks on chromosome 10, whereas neighboring units on chromosome 8 showed little correlation in length. This contrast, together with the distinct repertoires of rDNA unit subtypes reported for the two *Arabidopsis* loci,^47^ suggests that the organization of tandemly repeated genes can follow distinct evolutionary trajectories within a single genome. Given the previously reported differences in nucleolar organizer activity between porcine chromosomes 8 and 10,^16^ it will be of interest to determine whether divergence in array structure contributes to chromosome-specific regulation of rRNA transcription.

The sequences most difficult to assemble are often among the most difficult to characterize functionally. As in other mammalian T2T assemblies,^1,25,48,49^ satellite repeats, segmental duplications, and other repetitive elements predominated among the newly resolved sequences in Sscrofa_Du2.0, collectively accounting for approximately 90%. High sequence similarity among repeat copies limits the ability of short-read approaches to assign genetic variants, transcripts, and regulatory signals to individual loci.^13,33^ Assessing their contributions to phenotypic variation further requires extensive molecular and phenotypic data at the population scale. To address these challenges, we integrated single-molecule chromatin profiling with population-scale genomic, transcriptomic, and phenotypic analyses, enabling a systematic assessment of newly resolved sequences from regulatory activity to complex trait associations.

Across 291 Mb of newly resolved sequence, Fiber-seq identified candidate regulatory elements spanning approximately 16% of these regions. The recovery of six interferon genes within a single assembly gap illustrates how incomplete references can obscure the regulatory architecture of entire gene clusters. Complementing human T2T epigenomic studies,^33^ the predominantly tissue-restricted accessibility observations highlight the importance of broader tissue sampling for functional genome annotation. Newly resolved regions also harbored thousands of expression-associated variants and the lead variants for nearly 5% of QTLs identified across 300 traits in 2,197 pigs. At a previously fragmented locus associated with sperm motility across three independent cohorts (a highly heritable male fertility trait with no genetic loci detected in previous GWASs), we implicated *ADAM6-2* as a potential causative gene. Evolutionary analyses traced its origin specifically to the Sumatran wild boar lineage approximately 0.96 million years ago, coinciding with the global radiation of *Sus scrofa*, through co-duplication with adjacent *IGHV* segments within a recombination-suppressed region, suggesting a potential supergene-like architecture.^50^ Together, these findings suggest that reference genome incompleteness represents an underappreciated constraint on genetic discovery, particularly in recently duplicated regions.^2,13,51,52^ Revisiting existing population datasets with more complete assemblies and tissue-specific regulatory maps could uncover additional trait-associated loci and facilitate the prioritization of functional variants.^17,53–55^ Given the reduced collinearity of newly resolved regions across pig genomes, integrating haplotype-resolved assemblies from diverse breeds with functional genomic and phenotypic resources could advance the development of a functionally annotated pig pangenome and improve our understanding of the genetic basis of economically important traits.^18^

### Limitations of the study

Despite an estimated QV of 100 for both haplotypes of Sscrofa_Du2.0, the accuracy of highly repetitive regions remains difficult to establish. Residual heterozygous signals spanning 423 kb may reflect unresolved assembly or phasing errors, warranting further investigation and independent validation. Although a series of genetic and multi-omic analyses consistently implicated *ADAM6-2* as potential causal gene for sperm motility, its *Sus scrofa*–specific origin, high sequence similarity to other ADAM6 paralogs, and restricted expression in elongating spermatids and spermatozoa complicate functional validation using conventional cellular and animal models. Further studies that may overcome the obstacle posed by these duplicated genes with 99.86% sequence identity are still needed to establish its precise molecular mechanistic contribution to sperm motility and elucidate the underlying biological mechanisms.

